# Dual receptor specificity for sialic acid and human MHC-II in H5Nx influenza A viruses confers a fitness advantage in airway cultures and ferrets

**DOI:** 10.64898/2026.12.17.774827

**Authors:** Patricia Martínez-Barragán, Seok-Chan Park, Lu Liu, Josephine von Kempis, Umut Karakus, Marc Ledergerber, Gabriel Laghlali, Vivian Yan, Laura M. Arroyo-Fernández, Judith Bergada-Pijuan, Kaijun Jiang, Milagros Sempere Borau, Antoni G. Wrobel, Adolfo García-Sastre, Michael Schotsaert, Silke Stertz

## Abstract

Receptor specificity shapes the ability of zoonotic influenza A viruses (IAVs) to cross species barriers. The role for viral sialic acid preference is well established. Beyond sialic acid, major histocompatibility complex class II molecule (MHC-II) has emerged as proteinaceous receptor for IAV. Whether the use of this additional receptor affects IAV fitness in the mammalian respiratory tract is unclear. Here, we show that a subset of avian H5 IAVs, including highly pathogenic H5N1 and low-pathogenicity H5 isolates, can use both sialic acid and human MHC-II. MHC-II use was associated with higher infection levels in primary human airway cultures for MHC-II competent H5 IAV. In competition assays with a low pathogenic H5N2 virus pair, the virus capable of using MHC-II outcompeted its MHC-II incompetent counterpart in primary human nasal cultures and in samples from the upper respiratory tract of ferrets. These findings link dual receptor use to a fitness advantage in mammalian respiratory models, with possible implications for zoonotic potential.

## Introduction

IAVs are antigenically highly diverse. They are classified into subtypes based on the combination of their two surface glycoproteins, hemagglutinin (HA) and neuraminidase (NA). To date, 19 HA subtypes and 11 NA subtypes have been reported^1^. IAVs circulate in a wide range of animal hosts. Aquatic birds are their principal reservoir, but IAVs also infect poultry, swine, bats and other mammals^2^. Spillover of novel subtypes into humans remains a persistent pandemic threat. Three avian subtypes (H5Nx, H7Nx and H9Nx) are under close surveillance for pandemic potential because of their ability to infect humans through direct contact with poultry^3^. Although sustained human-to-human transmission has not been observed, zoonotic infections, particularly of H5N1, have increased in recent years. In 2020, the clade 2.3.4.4b from the H5N1 subtype started to spread extensively in wild birds and poultry in Eurasia and North America. Since then, the outbreak has spread to South America and Antarctica and mammal to mammal transmission has been described for novel hosts (dairy cows, minks and sea lions)^4–7^. It is thus pertinent to understand the mechanisms underlying zoonotic transmission to identify high risk viruses for surveillance.

Viral entry is a key barrier to cross-species transmission and depends on interaction of HA with host cell receptors. Canonically, IAVs bind sialic acid, and adaptation from preference for α2,3-linked sialic acid to specificity for α2,6-linked sialic acid is required but not sufficient for efficient zoonotic transmission^2,8,9^. This focus on glycan binding, including the type, length, topology, and modifications of the glycan itself, has long framed studies of zoonotic adaptation in IAVs. Not all IAVs, however, use sialic acid for entry: H17N10, H18N11, and H19 instead use MHC-II as a receptor^10–13^. Recent work showed that some IAVs can use both, glycan receptors and MHC-II. This dual receptor specificity was reported in a broad range of H2N2 viruses, as well as in one human H3N2 virus and one porcine H3N2 virus^14,15^. However, the prevalence and evolutionary consequences of such dual receptor specificity across IAVs remain unknown.

Here, we reveal that H5Nx IAVs can possess dual receptor specificity for sialic acid and MHC-II. We show that MHC-II competence is detected to different levels in different H5 IAVs and that strains from clade 2.3.4.4b are among the viruses that display dual receptor specificity. Using pairs of isogenic H5Nx viruses that only differ in MHC-II entry competence but not in sialic acid-based entry properties we further reveal that MHC-II entry competence provides a fitness advantage in primary human airway cultures and *in vivo*. These findings identify MHC-II entry competence as a novel viral trait that can impact a virus’ zoonotic potential.

## Results

To investigate if IAV subtypes other than H2 can possess dual receptor specificity for sialic acid and the human MHC-II complex Human Leukocyte Antigen DR (HLA-DR), we aimed to map sequence traits in H2 that are required for HLA-DR entry competence. In our previous work we had found that substituting amino acids in positions 114, 116, 125a and 126 (H3 numbering, “a” indicates a gap in H3 sequence) in HA of the HLA-DR entry competent human H2 strain A/Japan/305/1957 (JP/57) to the positions found in the North American avian H2 isolate A/Mallard/New York/1978 (NY/78), strongly reduced HLA-DR usage^14^. To test if all four substitutions were required for efficient HLA-DR entry, we generated H2 JP/57 mutants, incorporated them into virus-like particles (VLPs), and infected engineered Calu-3 control cell lines (Calu-3 HLA-DRA KO-ctrl) or Calu-3 expressing HLA-DR (Calu-3 HLA-DRA KO-HLA-DRA). This approach revealed that the double substitution S114R/K125aR was sufficient to disrupt HLA-DR entry in two different VLP systems (Fig. 1a, Supp. Fig. 1a). Moreover, reverting these positions in the avian isolate (NY/78) rendered it HLA-DR entry competent (Supp. Fig. 1b). Analysis of HA structures suggested that the presence of R at position 125a, unlike K, may enable an electrostatic interaction with E255 (Fig. 1b, Supp. Fig. 1c). As E255 is conserved in HA of the HLA-DR competent strains from subtypes H2, H18 and H17 but not in HLA-DR incompetent H1 and H6 strains^14^ (Fig. 1c) we hypothesized that E255 is required for HLA-DR mediated entry and that the presence of R125a limits the availability of this residue for receptor engagement. Of note, while H19 HA can use certain MHC-IIs for host cell entry it cannot use HLA-DR and does not carry E255, further strengthening the correlation. To test our hypothesis, we substituted residue 255 (E255R and E255W) in HA of JP/57 and assessed HLA-DR usage with two different VLP systems. A single substitution at position 255 was sufficient to disrupt HLA-DR entry, in the presence or absence of sialic acid (Fig. 1d, Supp. Fig. 1d, e). Moreover, the E255W substitution abrogated entry of bat-derived H18N11-pseudotyped VLPs, which showed detectable incorporation of mutant HA (Fig. 1e, Supp. Fig. 1f). We also attempted to confer MHC-II entry competence by replacing R255 or W255 in H1 and H6 HAs. In most cases this resulted in a non-functional HA as indicated by a complete loss of VLP entry, precluding assessment of viral entry. Only HA of the H1N1 strain A/Duck/Alberta/1/1976 (ALB/76) remained entry-competent upon a W255E substitution and this substitution conferred MHC-II entry competence (Supp. Fig. 1g). Together, these results identify S114, K125a and E255 as critical residues for HLA-DR entry in H2 HA and highlight E255 as shared residue among the HLA-DR-competent strains.

**Figure 1.**
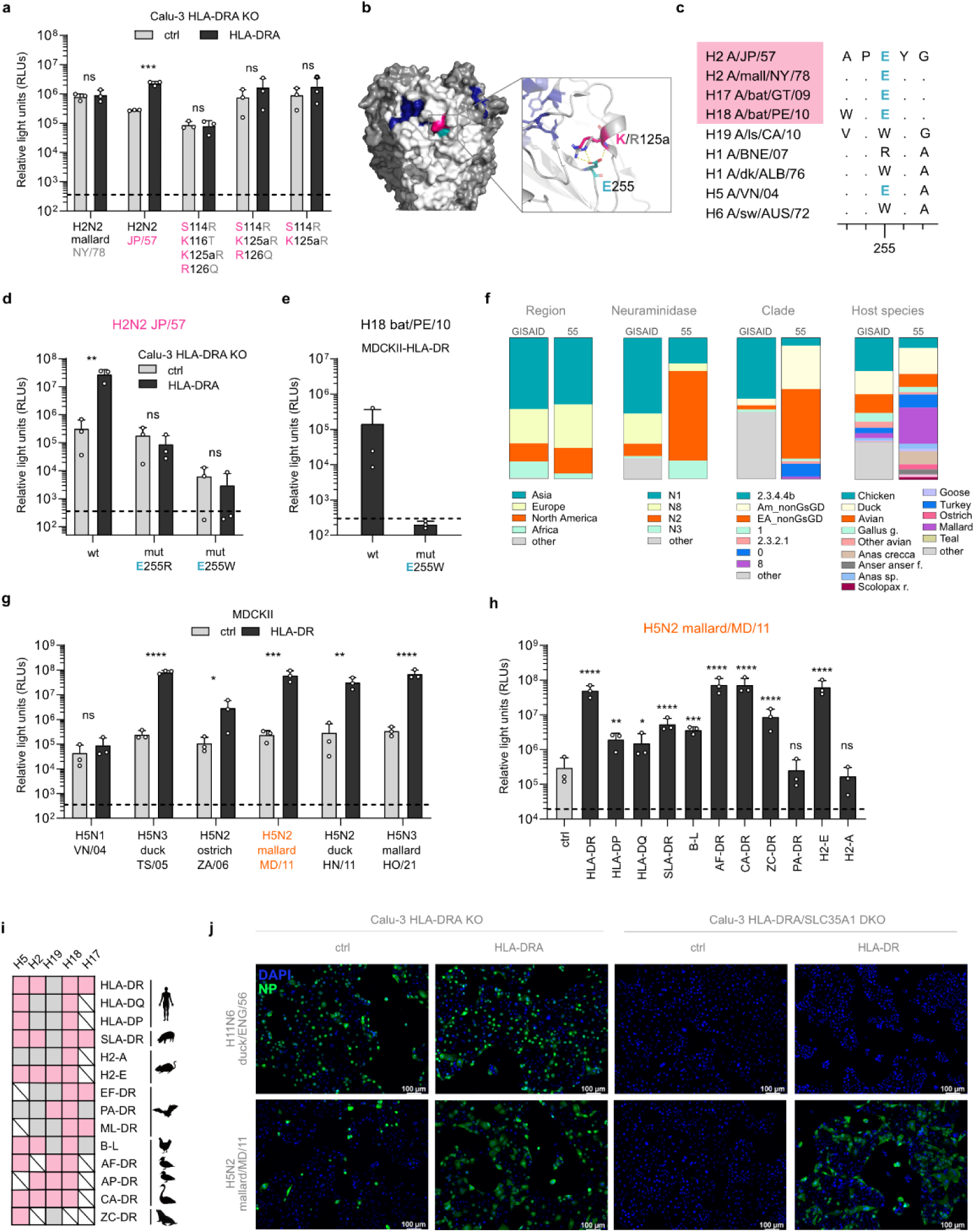
H5Nx influenza A viruses can possess dual receptor specificity for sialic acid and MHC-II. (a) Calu-3 HLA-DRA KO-HLA-DRA or -ctrl cells were infected with luciferase-encoding, HIV-based VLPs pseudotyped with the negative control H2N2 (mallard/NY/78) or H2N2 (JP/57) carrying wild type H2 or the indicated mutants. Luciferase activity was measured at 72 hours post-infection (hpi) as a readout for VLP entry. (b) Left: Surface representation of the trimeric head domain of H2 JP/57 HA (PDB: 2WRD^31^) visualized in PyMOL. The analysed protomer is colored in white, the remaining two are colored in gray. The residue 125a is highlighted in pink, the residue E255 is highlighted in teal, and the sialic acid binding site is highlighted in dark blue. Right: Inside the box, residues K/R125a, and E255 are shown as sticks and the remainder of the structure as cartoon. The predicted electrostatic interactions between K/R 125a with E255 are represented as dashed yellow lines. (c) Amino acid sequence alignment of HA in position (253-257) across HAs from different subtypes. Dots indicate conservation with H2 A/JP/57 sequence. The strains with MHC-II entry competence are highlighted in pink. (d) MDCKII-HLA-DR or -ctrl cells were infected with luciferase-encoding rVSVΔG pseudotyped with H2N2 (JP/57) carrying wild type H2 or the indicated mutants. Luciferase activity was measured at 7 hpi. (e) MDCKII-HLA-DR cells were infected with luciferase-encoding rVSVΔG pseudotyped with H18 bat/PE/10 carrying the wild type H18 or mutant E255W. Luciferase activity was measured at 7 hpi. (f) Distribution of the 55 candidate H5 isolates based on region, neuraminidase, clade and host species in comparison to the complete GISAID H5 dataset. (g) MDCKII-HLA-DR or -ctrl cells were infected with rVSVΔG pseudotyped with indicated H5s and N1 VN/04, N2 mallard/NY/78, N3 duck/TS/05 or N3 mallard/HO/21. Luciferase activity was measured at 7 hpi. (h) HEK293T cells were co-transfected with expression plasmids encoding HLA-DR, -DP, -DQ or the HLA-DR orthologue from pig (*Sus scrofa*, SLA-DR), chicken (*Gallus gallus*, B-L), tufted duck (*Aythya fuligula*, AF-DR), black swan (*Cygnus atratus*, CA-DR), sea lion (*Zalophus californianus*, ZC-DR), black flying fox (*Pteropus alecto*, PA-DR), mice (*Mus musculus*, H2-E) or the HLA-DQ ortholog in mice (*Mus musculus*, H2-A). At 48 h post-transfection, cells were infected with rVSVΔG pseudotyped with H5 mallard/MD/11 and N2 mallard/NY/78. Luciferase activity was measured at 7 hpi. (i) Heatmap including breadth of MHC-II usage across ecologically relevant host species for indicated HAs. Positive entry via MHC-II is highlighted in pink, negative entry, in gray, and unconfirmed, in white. (a, d, e, g, h) Data are means ± s.d. from n = 3 independent experiments. Dashed line indicates limit of detection. Statistical significance in panels a, d, e and g was determined using an unpaired two-tailed t-test on log-transformed RLUs. *p ≤ 0.05, **p ≤ 0.01, ***p ≤ 0.001, ****p ≤ 0.0001. Statistical significance in panel h was determined using an ordinary one-way ANOVA on log-transformed RLUs, each condition was compared to the control and corrected for multiple comparison with Dunnett test. Adjusted p-value: *p ≤ 0.05, **p ≤ 0.01, ***p ≤ 0.001, ****p ≤ 0.0001. (j) Calu-3 HLA-DRA KO-HLA-DRA or -ctrl cells and Calu-3 HLA-DRA/SLC35A1 DKO-HLA-DR or -ctrl cells were infected with the authentic H5N2 A/mallard/MD/11 virus (MOI 1) or a negative control virus, H11N6 A/duck/England/1/56 (MOI 5). At 7 hpi, cells were fixed and stained for IAV nucleoprotein (NP) in green and cell nuclei in blue (DAPI). Images shown are representative from n = 2 independent experiments. Scale bar, 100 µm. “Mall”, mallard. “Ls”, Lesser scaup. “Dk”, duck. “Sh”, shearwater.

We noted that the H5 strain A/Vietnam/1203/2004 (VN/04) was an exception as it carried E255 but had tested negative for MHC-II entry competence^14^ (Fig. 1c). This led us to hypothesize that potentially H5 IAVs could harbour dual receptor specificity and prompted us to search for H5 strains that carry S114 and K125a in addition to E255. In line with VN/04 testing negative, it did not meet these criteria, but we identified 55 H5 strains that possess all three residues. To explore diversity among these candidate strains, we classified isolates by geographic region, neuraminidase subtype, pathogenicity and host species. While no clear regional bias was observed, the combination of S114-K125a-E255 was enriched in mallard isolates paired with N2 or N3 neuraminidase and in Eurasian low pathogenic H5 viruses (EA_non-GSGD lineage) compared to all H5 sequences available on GISAID (Fig. 1f). Based on the phylogenetic tree we selected five diverse isolates for functional testing and pseudotyped VLPs with H5 from A/Mallard/Tsukuba/2005 (TS/05), A/Ostrich/South Africa/2006 (ZA/06), A/Mallard/Maryland/2011 (MD/11), A/Duck/Hunan/2011 (HN/11), and A/Mallard/Hokkaido/2021 (HO/21) along with VN/04 as a negative control (Supp. Fig. 2). All five candidate isolates showed robust enhancement of VLP entry upon MHC-II expression, revealing dual receptor specificity in H5 IAVs (Fig. 1g, Supp. Fig. 3a). From a panel of human MHC-II isotypes and non-human orthologues, VLPs pseudotyped with H5N2 from MD/11 displayed robust entry enhancement upon expression of tufted duck AF-DR, human isotypes HLA-DP and HLA-DQ, mouse H2-E, sea lion ZC-DR, swine SLA-DR, swan CA-DR, and chicken B-L (Fig 1h). In comparison to H2 IAVs, this pattern of host MHC-II specificity was broader. For example, human HLA-DQ and HLA-DP could be used by MD/11 but not by H2 IAVs (Fig. 1i). Importantly, HLA-DR entry competence was not limited to VLP systems but could be confirmed with authentic MD/11 H5N2 virus. Whereas the control avian H11N6 strain could not enter cells via HLA-DR, strain MD/11 displayed an HLA-DR-mediated boost of infection in the presence and absence of sialic acid (Fig 1j).

**Figure 2.**
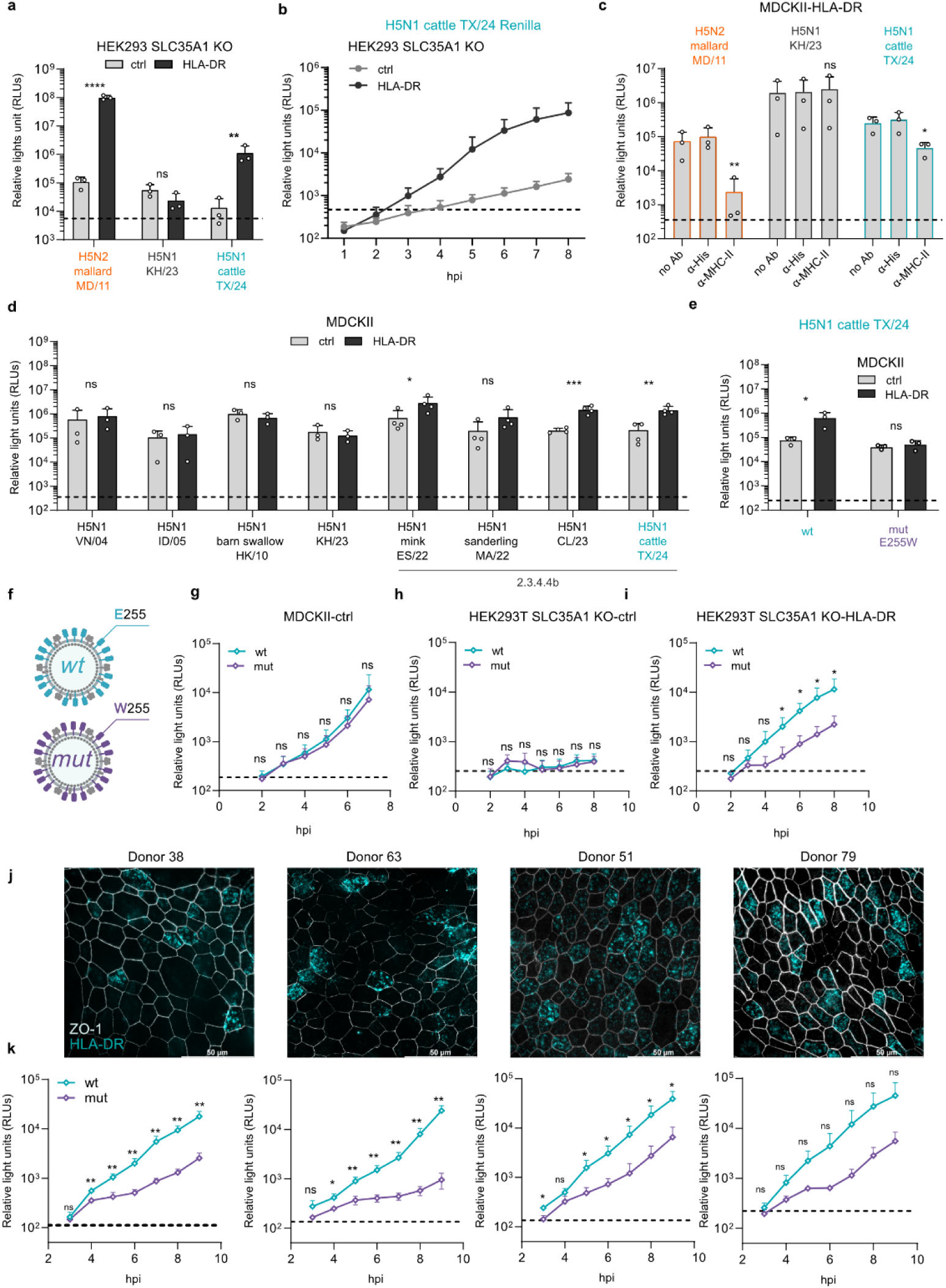
HLA-DR entry competence possessed by 2.3.4.4b H5N1 isolates enhances infection of respiratory primary human epithelial cultures. (a) HEK293 SLC35A1 KO-HLA-DR cells were infected with rVSVΔG pseudotyped with indicated H5 and N2 mallard/NY/78 or N1 VN/04. Luciferase activity was measured at 7 hours post-infection (hpi). (b) Cells described in (a) were infected with a Renilla luciferase virus pseudotyped with H5 cattle/TX/24. Luciferase activity was measured at indicated time points. (c) MDCKII-HLA-DR cells were untreated or pre-treated with an antibody α-His-Tag or α-MHC-II and infected with rVSVΔG pseudotyped with indicated H5s and N2 mallard/NY/78 or N1 VN/04. Luciferase activity was measured at 7 hpi. (d) MDCKII-HLA-DR or -ctrl cells were infected with rVSVΔG pseudotyped with indicated H5s and N1 VN/04. Luciferase activity was measured at 7 hpi. (e) MDCKII-HLA-DR or -ctrl were infected with rVSVΔG pseudotyped with cattle/TX/24 H5 wildtype (wt) or mutant (mut) and N1 from VN/04. (f) Schematic depiction of an isogenic H5N1 Renilla virus pair. The recombinant (7+1) viruses contain 7 segments from an avian strain H5N1 VN/04, and the H5 wt or mut E255W from cattle/TX/24. (g) MDCKII-ctrl cells were infected with Renilla luciferase viruses pseudotyped with H5 cattle/TX/24 wt or mut E255W. Luciferase activity was measured at indicated time points. (h, i) HEK293 SLC35A1 KO-ctrl (h) or -HLA-DR (i) were infected with Renilla luciferase viruses pseudotyped with H5 cattle/TX/24 wt or mut E255W. Luciferase activity was measured at indicated time points. (j) Differentiated primary nasal (donors 38 and 63) or bronchial (donors 51 and 79) human epithelial cultures were stained for tight junctions (anti-ZO1; gray), and surface HLA-DR (cyan). Z-stacks were transformed into maximum projection images. Representative images shown with fluorescence intensity values of 650-3000 for ZO-1 and 100-1500 for HLA-DR (donors 38 and 63) and values of 650-3000 for ZO-1 and 500-8000 for HLA-DR (donors 51 and 79). Scale bar, 50 µm. (k) Primary human epithelial cultures from four donors (from left to right: 38, 63, 51 and 79) were infected with Renilla luciferase viruses pseudotyped with H5 cattle/TX/24 wt or mut E255W. Luciferase activity was measured at indicated time points. The data are means ± s.d. from n = 3 independent experiments (a, b, c, d (pre-2.3.4.4b isolates), e and k) or n = 4 independent experiments (d (2.3.4.4b isolates), g, h, i). Statistical significance was determined using an unpaired two-tailed t-test on log-transformed RLUs. *p ≤ 0.05, **p ≤ 0.01, ***p ≤ 0.001, ****p ≤ 0.0001. Dashed line indicates limit of detection.

**Figure 3.**
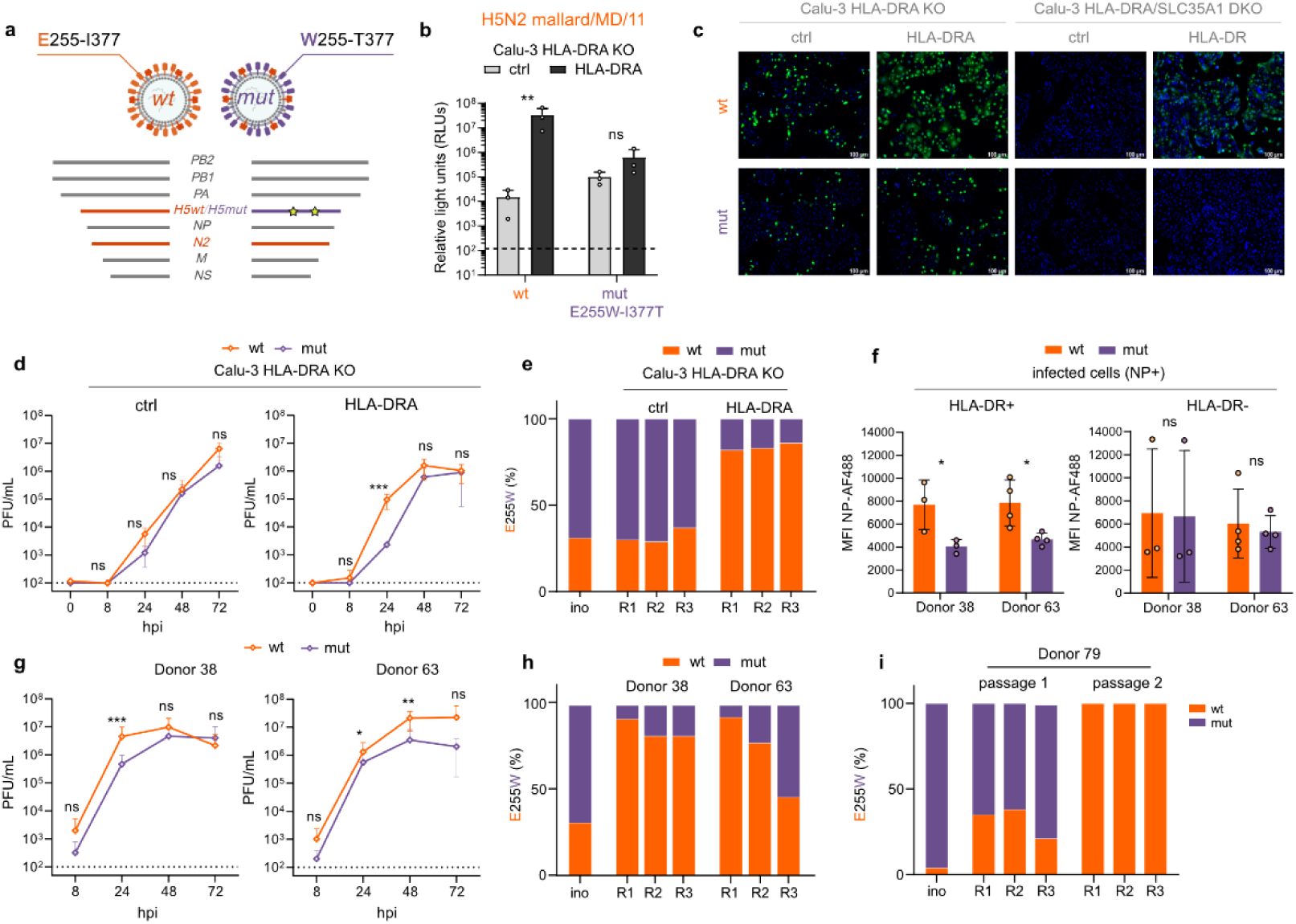
HLA-DR entry competence confers an advantage for infection of primary human nasal cultures. (a) Schematic depiction of isogenic H5N2 virus pair generated by reverse genetics. The recombinant (6+2) viruses contain 6 internal segments from H1N1 WSN/33, and the H5 (wild type (wt) or mutant (mut, E255W-I377T)) and N2 segments from mallard MD/11. (b) Calu-3 HLA-DRA KO-HLA-DRA or -ctrl were infected with luciferase-encoding rVSVΔG pseudotyped with mallard/MD/11 H5 (wt or mut, E255W-I377T) and N2 from mallard/NY/78. Luciferase activity was measured at 7 hours post-infection. Dashed line indicates limit of detection. Data are means ± s.d. from n = 3 independent experiments. Statistical significance was determined using an unpaired two-tailed t-test on log-transformed RLUs. *p ≤ 0.05, **p ≤ 0.01 (c) Calu-3 HLA-DRA KO-HLA-DRA or -ctrl and Calu-3 HLA-DRA/SLC35A1 DKO-HLA-DR or -ctrl were infected with (6+2) H5N2 mallard/MD/11 wt or mut virus (MOI 1). At 7 hpi, cells were fixed and stained for IAV NP in green and cell nuclei in blue (DAPI). Images shown are representative from n = 2 independent experiments. Scale bar, 100 µm. (d) Calu-3 HLA-DRA KO-HLA-DRA or -ctrl were infected with (6+2) H5N2 mallard/MD/11 wt or mut virus at MOI 0.1. At the indicated times, supernatant was collected, and virus titer was determined by plaque assay on MDCK cells. Data are means ± s.d. from n = 3 independent experiments. Statistical significance was determined using an unpaired two-tailed t-test on log-transformed PFU/mL. *p ≤ 0.05, **p ≤ 0.01, ***p ≤ 0.001. (e) Calu-3 HLA-DRA KO-HLA-DRA or -ctrl were infected with a virus mixture of (6+2) mallard/MD/11 wt (E255, 31%) and mut (W255, 69%) at an MOI of 0.1. At 72 hpi, the supernatant was collected, viral RNA was extracted, and the proportion of E or W at position 255 was determined by amplicon RT-PCR and Illumina Next Generation Sequencing. Data from n = 3 independent experiments. (f) Differentiated primary human nasal epithelial cultures from two donors (38 and 63) were infected with recombinant H5N2 mallard/MD/11 wt or mut virus (6×10^5^ PFU/insert) for 8 h. Cells were stained for surface HLA-DR, followed by intracellular viral NP (AF-488) and MFI for NP staining was quantified for HLA-DR negative and positive cells by flow cytometry. MFI, Mean Fluorescence Intensity. Data are means ± s.d. from n = 3 (donor 38) and n = 4 (donor 63) independent experiments. Statistical significance was determined by two-way ANOVA. *p ≤ 0.05. (g) Primary human nasal epithelial cultures from two donors (38 and 63) were infected with recombinant H5N2 mallard/MD/11 wt or mut virus at MOI 0.5. At the indicated times, supernatant was collected, and virus titer was determined by plaque assay on MDCK cells. Data are means ± s.d. from n = 9 independent experiments. Statistical significance was determined using an unpaired two-tailed t-test on log-transformed PFU/mL. *p ≤ 0.05, **p ≤ 0.01, ***p ≤ 0.001. (h) Primary human nasal epithelial cultures from two donors (38 and 63) were infected with a virus mixture of recombinant H5N2 mallard MD/11 wt (E255, 31%) and mut (W255, 69%) at an MOI of 0.1. At 72 hpi, the supernatant was collected, viral RNA was extracted, and the proportion of E or W at position 255 was determined by amplicon RT-PCR and Illumina Next Generation Sequencing. Data from n = 3 independent experiments. (i) Primary human bronchial epithelial cultures from donor 79 were infected in two serial passages (p) with an initial inoculum of virus mixture of recombinant H5N2 mallard/MD/11 wt (E255, 4%) and mut (W255, 96%) at an MOI of 0.1. For each passage, at 72 hpi, the supernatant was collected, and the proportion of E or W at position 255 was determined by amplicon RT-PCR and Illumina Next Generation Sequencing. Data from n = 3 independent experiments. “Ino” = inoculum, “R” = repeat.

Among the 55 H5 IAV strains carrying S114-K125a-E255 11 isolates were from high pathogenicity clades (including three isolates from the 2.3.4.4b clade) (Supplementary Table 1). For the three 2.3.4.4b isolates, the available H5 sequences in the database were incomplete and could therefore not be included in functional assessment. We therefore selected A/Cattle/TX/24 (TX/24) from clade 2.3.4.4b and A/Cambodia/NPH230032/2023 (KH/23) from clade 2.3.2.1e and tested them for MHC-II entry competence. The HAs of both these viruses contain K125a and E255 but R114 rather than S114. Nevertheless, we detected HLA-DR-mediated entry for TX/24 but not for KH/23 in sialic acid-negative cells (Fig. 2a), as well as in sialic acid-positive cells (Supp. Fig. 3b). While the effect was modest compared to MD/11, we could validate it with a reporter virus system (Fig. 2b) and by blocking entry of TX/24 by pre-incubation of cells with an MHC-II-specific antibody (Fig. 2c). Of note, A/cattle/TX/24 also entered cells via duck MHC-II but not via bovine MHC-II (Supp. Fig. 3c, d).

Next, we expanded the panel of HAs from the high pathogenicity clades to include more strains from clade 2.3.4.4b but also more strains from earlier clades, ranging from clade 1 to 2.3.2.1 (Supplementary Table 2), and tested them for MHC-II entry competence. In line with the results for strains KH/23 and TX/24, we only detected dual receptor specificity in clade 2.3.4.4b despite all strains sharing K125a-E255 but not S114 (Fig. 2d, Supp. Fig. 3e). These results suggest that there are additional yet-to-be identified residues that can impact HLA-DR entry competence. However, sequence alignments did not reveal candidate residues that correlated with the phenotype across all strains tested. Taken together, these results demonstrate that H5Nx viruses can display dual receptor specificity. The H5 isolates carrying S114-K125a-E255 showed a strong HLA-DR-mediated entry phenotype. Isolates from the 2.3.4.4b clade, despite having only K125a and E255, also showed HLA-DR-mediated entry competence, although to a lesser degree.

Given that the substitution E255W led to a loss of MHC-II entry competence in H2 we then generated a variant carrying an E255W substitution for TX/24 and found that the variant had lost MHC-II entry competence (Fig. 2e). This result could be used to test if the modest MHC-II entry competence observed for TX/24 would be biologically meaningful. We generated a pair of TX/24 reporter viruses with E255 (wt) or W255 (mut) (Fig. 2f). The wildtype and the variant displayed equal infection levels in cells only displaying sialic acid but no MHC-II (Fig. 2g). In contrast, the variant was attenuated in cells expressing MHC-II but not sialic acid (Fig. 2h-i), suggesting that the two viruses differ only in MHC-II entry competence. Next, we employed primary human airway cultures to compare infection levels for the two reporter viruses. In line with our previous report, we detected HLA-DR expression across all donors, both in nasal and in bronchial cultures, in the absence of infection or stimulation (Fig. 2j). When we infected the cultures with the two reporter viruses, we observed a clear advantage for the wild-type virus, indicating that the MHC-II entry competence of TX/24 can boost infection of primary human airway cultures (Fig. 2k). To evaluate the contribution of HLA-DR-mediated entry to IAV fitness in the context of a replication-competent virus, we generated an isogenic H5N2 virus pair differing only in capacity for HLA-DR entry. Both viruses contain the internal gene segments of the laboratory-adapted H1N1 strain A/WSN/33 (WSN) and the H5 (wild-type or E255W mutant) and N2 segments of the low pathogenic strain MD/11. During rescue and/or passaging of the mutant, an additional HA substitution (I377T) emerged in multiple viral clones (Fig. 3a). We first confirmed that the mutant E255W-I377T showed impaired HLA-DR usage in a VLP entry assay (Fig. 3b). The recombinant virus pair was then tested in cell lines engineered to express sialic acid, HLA-DR, or both. Viral entry was assessed by nucleoprotein (NP) immunofluorescence and quantified by growth kinetics over 72 h. In line with our predictions, the mutant virus lacked HLA-DR usage but displayed comparable growth and infection efficiency on sialic acid-positive, HLA-DR-negative cells, allowing isolation of HLA-DR-specific effects (Fig. 3c, d).To test for a fitness advantage, we infected cells with a mixture of wildtype (31%) and mutant (69%). After 72 h, supernatants from three independent infections were harvested and the prevalence of both variants was determined. While no change in the ratio of wildtype to mutant was observed when the virus mix was grown on HLA-DR negative cells, the wildtype rapidly dominated the population (83.6%) when the mix was grown on HLA-DR positive cells, demonstrating a strong HLA-DR-dependent competitive advantage within one passage (Fig. 3e).

We next examined the impact of HLA-DR entry competence on viral fitness in primary human nasal epithelial cultures. Co-staining of HLA-DR and ciliated (tubulin) and secretory (MUC5AC) cell markers revealed that HLA-DR could be detected in both, ciliated and secretory cells (Supp. Fig. 4a), the two cell types known as targets for IAV^16–18^. When analysing levels of viral NP as a marker of viral replication in infected cells we observed similar levels of NP for the two viruses in HLA-DR negative cells (Fig. 3f). In contrast, NP levels were significantly higher for the wildtype virus compared to the mutant in HLA-DR positive cells, indicating that HLA-DR entry competence indeed enhances infection levels in HLA-DR positive cells (Fig. 3f, Supp. Fig. 4b, c). Moreover, the wildtype virus achieved significantly higher titers in primary nasal cultures than the mutant lacking HLA-DR entry competence (Fig. 3g). Lastly, competition experiments in these cultures, initiated with the 69% mutant/31% wildtype mixture tested in the engineered Calu-3 cell lines, showed that the wildtype outcompeted the mutant after 72 h in both donors (Fig. 3h). Even when the virus mixture was biased with a 96:4 ratio towards the MHC-II incompetent virus, we observed that the MHC-II competent virus became dominant within two passages in three out of three experiments (Fig. 3i), demonstrating that HLA-DR-mediated entry provides a competitive advantage in primary nasal airway cultures also in the context of a replication-competent virus.

**Figure 4.**
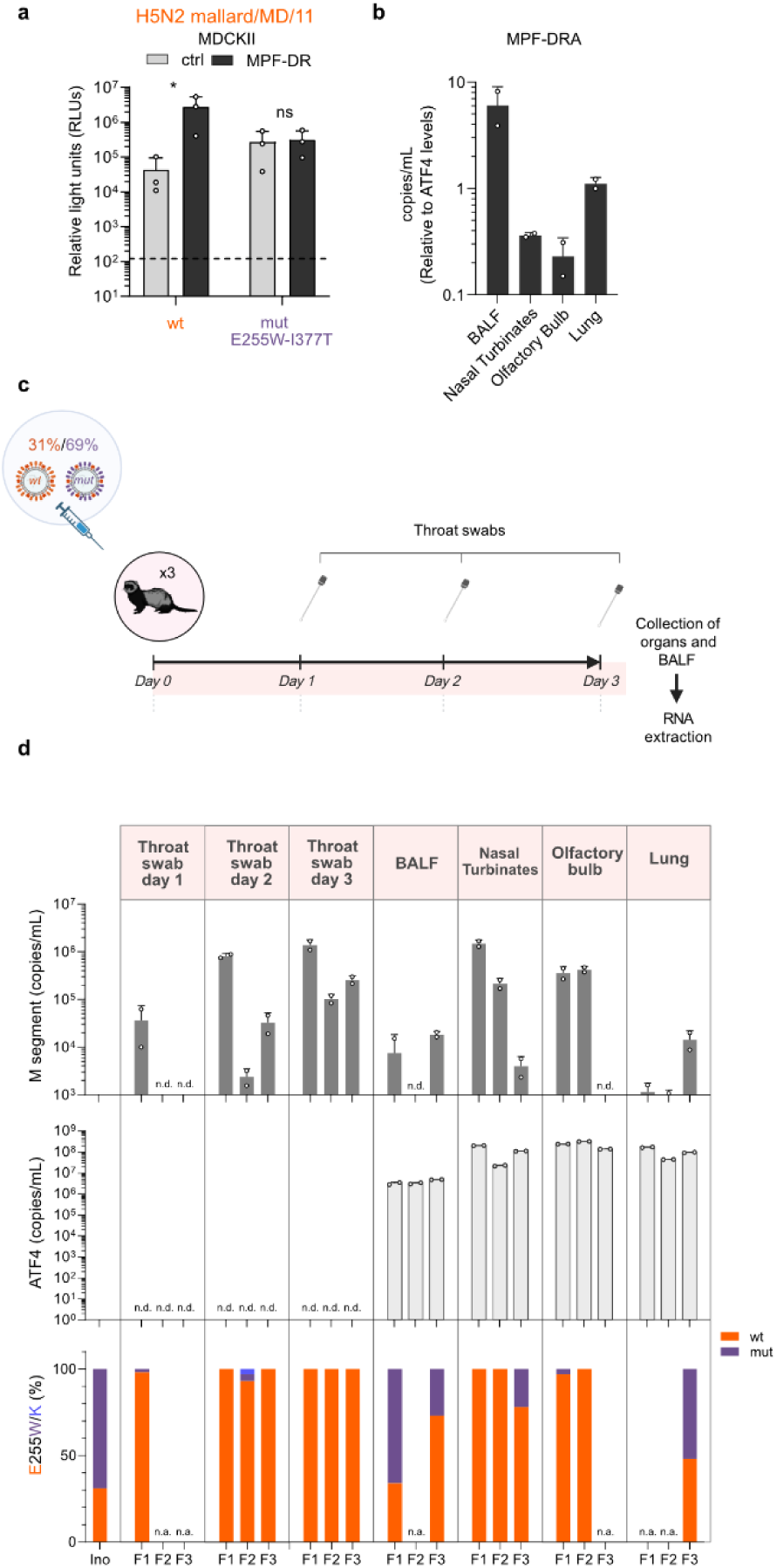
**MHC-II entry competence confers an advantage for infection *in vivo*** (a) MDCKII-ctrl or -MPF-DR (MHC-II orthologue from ferret, *Mustela putorius furo*) were infected with rVSVΔG pseudotyped with mallard/MD/11 H5 (wild type (wt) or mutant (mut, E255W-I377T)) and N2 from mallard/NY/78. Luciferase activity was measured at 7 hours post-infection. Dashed line indicates limit of detection. Data are means ± s.d. from n = 3 independent experiments. Statistical significance was determined using an unpaired two-tailed t-test on log-transformed RLUs. *p ≤ 0.05. (b) RNA was extracted from indicated tissue samples from two uninfected ferrets. Levels of MPF-DR alpha chain (MHC-II alpha chain orthologue from ferret, *Mustela putorius furo*) were quantified by dPCR and normalized to copies of housekeeping gene ATF4. (c) Schematic depiction of experimental design of *in vivo* experiment including IAV infection of 3 ferrets over the course of 3 days. On day 0, each ferret was intranasally inoculated with 1.5×10^5^ PFUs of virus mixture of (6+2) mallard/MD/11 wild type (E255, 31%) and mutant (W255-I377T, 69%). On days 1-3, throat swabs were collected for each ferret and on day 3 the experiment was terminated and tissue from nasal turbinates, trachea and lung lobes was collected, as well as the bronchoalveolar lavage fluid (BALF). RNA was extracted from all the samples to perform quantification of viral genome copies, and viral variant recalling. (d) dPCR was performed on RNA extracted from the indicated samples to quantify copies of viral M segment (top panel) and housekeeping gene ATF4 (middle panel). For the top panel, data are means ± s.d. from n = 2 independent experiments and for the middle panel data are means ± s.d. from n = 2 technical replicates. For infected tissues, the proportion of indicated amino acid residues at position 255 in the viral population after 3 days of infection was determined by amplicon RT-PCR and Illumina Next Generation Sequencing. Data from n = 3 ferrets. “Ino” = inoculum, “F” = ferret.

Next, we aimed to compare the virus pair differing only in MHC-II entry competence for their fitness *in vivo*. To test if the ferret model could be used, we generated MDCK cells stably expressing the ferret MHC-II complex MPF-DR and tested the infection levels of VSV-based VLPs pseudotyped with H5N2 from MD/11, either with wild-type HA or HA carrying substitutions E255W and I377T. While both HAs conferred comparable infection levels on sialic acid-positive cells (MDCKII-ctrl), only the wild-type HA displayed a boost of infection in the presence of MPF-DR (Fig. 4a). We also determined expression levels of MPF-DRA in respiratory tissues and bronchoalveolar lavage fluid (BALF) in samples from two uninfected ferrets. We observed levels comparable to the expression of the housekeeping gene ATF4, suggesting substantial MHC-II expression in the resident immune cells recovered in BALF, the upper and lower respiratory tracts, and the olfactory bulb, a site of neuroinvasion reported for several H5Nx strains in ferrets^19^ (Fig. 4b). Together, these findings supported our choice of the ferret model. We used the same 69/31% virus mix validated in the Calu-3 cell lines (Fig. 3e) and tested in the primary cultures (Fig. 3h) and infected three ferrets. Throat swabs were taken on d1, d2 and d3 post infection and respiratory tissues, as well as BALF, were collected on d3 when the experiment was terminated (Fig. 4c). As virus selection requires ongoing viral replication, we first determined viral genome copies across all samples (Fig. 4d top row). In the throat swabs we detected viral RNA from d1 in one ferret and from d2 in the two other ferrets. High levels of viral RNA were also detected in the nasal turbinates and the olfactory bulb samples, whereas only low viral RNA levels were present in the BALF and one lung sample. As total RNA levels were consistent across the tissue and BALF samples (Fig 4d middle row) these data suggest that virus replication was largely confined to the upper airways. Furthermore, they indicated that viral replication levels would be high enough to assess differences in viral fitness in the throat swabs, the nasal turbinate and the olfactory bulb samples. Indeed, when determining the prevalence of both variants we found that the MHC-II competent E255-carrying wildtype had outcompeted the variant in all throat swab, nasal turbinate and olfactory bulb samples with detectable viral RNA (Fig. 4d bottom row). Together, these data suggest a clear advantage of the MHC-II competent virus over the MHC-II incompetent virus in the ferret model.

## Discussion

Our findings reveal that a subset of IAV of the H5Nx subtype, including highly pathogenic H5N1 viruses from clade 2.3.4.4b, possess dual receptor specificity for both sialic acid and HLA-DR. We show that engagement of HLA-DR confers a significant advantage for viral entry, replication, and fitness in human airway epithelial cultures and *in vivo* in the ferret model, suggesting that dual receptor specificity can impact the zoonotic potential of IAV.

The discovery that bat H18 IAVs use MHC-II as entry receptor raised several questions: whether MHC-II use extends beyond bat IAVs, whether a single haemagglutinin can recognise both MHC-II and sialic acid and - if so - whether using MHC-II provides a fitness advantage, and finally how using MHC-II as a receptor impacts the infection outcome. Avian H19 answered the first question, and our previous work on H2N2 showed that either receptor could independently support cell entry, establishing dual receptor specificity^11,14^. Cardenas et al. subsequently reported this property in one human and one porcine H3N2 strain^15^.

Here, we used residues S114, K125a and E255 identified to be required for MHC-II entry competence in H2 HAs to reveal dual receptor use in H5 IAVs. These residues do not constitute a comprehensive or universal motif for MHC-II entry competence as evidenced by the differences in MHC-II usage among the highly pathogenic avian H5N1 IAVs that cannot be traced back to the residues but also H17 and H18 HA having only E255 conserved. Nevertheless, these residues enabled us to reveal MHC-II entry in H5 IAVs, including strains from clade 2.3.4.4b, and this finding is supported by the description of MHC-II entry competence in H5 IAVs in a parallel study^20^.

The key question now is when and where does MHC-II get used for cell entry and how does this impact the outcome of infection. MHC-II is typically expressed on antigen-presenting cells (APCs). It has also been detected on epithelial cells, particularly type 2 pneumocytes, with epithelial expression more commonly reported after IFN-γ stimulation^21–24^. Using immunofluorescence, we detected MHC-II in ciliated and secretory cells in primary nasal and bronchial epithelial cultures from several human donors without IFN-γ stimulation. This finding is consistent with our earlier single-cell sequencing results in primary cultures^14^. We also detected the alpha chain of ferret MHC-II (MPF-DR) in BALF and in all respiratory tissues examined from two uninfected ferrets. We infer that APCs are the main source of MHC-II in BALF. In respiratory tissues, APCs may contribute, but we speculate that epithelial and other cell types account for much of the signal. Together, these observations support the hypothesis that MHC-II is available as an entry receptor on respiratory epithelial cells as well as on APCs, but a systematic comparison of expression across cell types, tissues and hosts remains to be conducted. Thus far, it was unknown whether dual receptor specificity for glycan receptors and MHC-II confers a fitness advantage compared to glycan receptor usage alone. We found that the virus with dual receptor specificity rapidly outcompeted its counterpart that could use only sialic acid for entry in primary nasal and bronchial airway cultures and in the ferret model. In the airway cultures, this advantage was observed for a virus pair with a highly pathogenic avian H5N1 backbone but also for a virus pair carrying H5 and N2 from a low-pathogenic avian H5N2 virus in a lab-adapted backbone. Receptor availability is necessary but does not guarantee receptor use, and abundant sialic acid could make MHC-II entry competence less consequential for infection levels or outcomes. The findings therefore suggest that dual receptor specificity can benefit avian IAVs in mammalian hosts, but they cannot be generalised to all hosts or cell types. Future studies should test the impact of dual receptor specificity in the context of a mammalian IAV in a mammalian host, as well as an avian IAV in an avian host. Moreover, direct comparisons of virus pairs differing only in MHC-II entry competence will be needed to assess its impact on pathogenicity and transmission. In summary, our results reveal that dual receptor specificity for sialic acid and MHC-II is more widespread than anticipated and can provide an advantage to an avian virus in a mammalian host. We therefore suggest that testing for dual receptor specificity can aid in the assessment of a virus’ zoonotic potential and should be included in future risk assessments of emerging IAVs.

## METHODS

### Cell lines

Human embryonic kidney cells (HEK) 293T (CRL-3216), human lung carcinoma cells Calu-3 (HTB-55), A549 (CCL-185) and Madin-Darby canine kidney (MDCK) (CCL-34) cells were purchased from the American Type Culture Collection (ATCC). Calu-3 HLA-DRA KO expressing HLA-DRA (Calu-3 HLA-DRA KO-HLA-DRA) or an empty vector control (Calu-3 HLA-DRA KO-ctrl), Calu-3 HLA-DRA/SLC35A1 double KO (DKO) cells and MDCKII stably expressing HLA-DR (MDCKII-HLA-DR) or an empty vector control (MDCKII-ctrl), were previously described^15^. All cell lines were cultured in Dulbecco’s modified Eagle medium (DMEM) (Gibco, 41966029) supplemented with 10% v/v fetal bovine serum (FBS) (Gibco, A5256701) and 100 U/ml penicillin/streptomycin (Gibco, 15070063). Calu-3 HLA-DRA KO-HLA-DRA and -ctrl cells were cultured in the presence of 1 µg/ml puromycin (InvivoGen, ant-pr-1) and MDCKII-HLA-DR and -ctrl cells were cultures in the presence of 1 µg/ml puromycin and 300 µg/ml hygromycin B (InvivoGen, ant-hg-1). Calu-3 HLA-DRA/SLC35A1 DKO cells reconstituted with HLA-DRA plus HLA-DRB1 (Calu-3 HLA-DRA/SLC35A1 DKO-HLA-DR) or an empty vector control (Calu-3 HLA-DRA/SLC35A1 DKO-ctrl) were generated by lentiviral transduction as previously described^14^. In brief, HLA-DRA was cloned into pLVX-IRES-neo (Clontech, 632181) using XhoI and BamHI restriction sites, as previously described^10^. The pLV-EF1a-HLA-DRB1-IRES-hygro plasmid was previously described^14^. Calu-3 HLA-DRA/SLC35A1 DKO cells, were co-transduced with either pLVX-HLA-DRA-IRES-neo and pLV-EF1a-HLA-DRB1-IRES-hygro or its corresponding empty vector controls and selected with 300 µg/ml hygromycin B and 1 mg/ml of geneticin (Gibco, 10131035). HLA-DR expression was confirmed by flow cytometry. MDCKII cells stably expressing H5 TX/24 (wt or mut) (MDCKII-H5-TX/24-wt or -mut) were generated by lentiviral transduction as previously described^14^. Briefly, cDNA encoding H5 TX/24 (wt or mut) (GISAID: EPI3158705) was synthesized (ThermoFisher) and cloned into lentiviral vector pLVX-IRES-puro (Clontech, 632183) using XhoI and NotI restriction sites (ThermoFisher, FD0595, ER0691). MDCKII cells were transduced with corresponding lentivirus and selected with 3.5 μg/mL puromycin. H5 expression was confirmed by flow cytometry or immunofluoresnce. MDCKII cells stably expressing BoLA-DR (MDCKII-BoLA-DR), AP-DR (MDCKII-AP-DR), MPF-DR (MDCKII-MPF-DR) and corresponding control cells (MDCKII-ctrl) were generated similarly. Briefly, cDNAs encoding BoLA-DRA (alpha chain, GenBank: BT021059.1), BoLA-DRB3 (beta chain, GenBank: BT029914.1), AP-DRA (alpha chain, NM_001310349.1), AP-DRB (beta chain, NM_001310815.1), MPF-DRA (alpha chain, XM_045074660.1) and MPF-DRB (beta chain, XM_045074661.1) were synthesized (ThermoFisher). Alpha and beta chains were cloned into pLVX-IRES-puro and pLVX-IRES-neo, respectively, using XhoI and NotI restriction sites. MDCKII cells were co-transduced with corresponding lentiviruses and selected with 3.5 μg/mL puromycin and 500 μg/mL geneticin. A549 cells stably expressing HLA-DR (A549-HLA-DR) were generated by lentiviral transduction with HLA-DRA (alpha chain, NM_019111.4) and HLA-DRB1 (beta chain, NM_001243965.1) or corresponding empty vector controls (A549-ctrl) as previously described^10^. A549-HLA-DR or -ctrl cells were selected with 1 μg/mL puromycin and 300 µg/ml hygromycin B. HEK293T cells and HEK293 SLC35A1 KO cells^25^ stably expressing HLA-DR were generated by lentiviral transduction with HLA-DRA (alpha chain, NM_019111.4) and HLA-DRB1 (beta chain, NM_001243965.1) (HEK293T-HLA-DR and HEK293 SLC35A1 KO-HLA-DR) or corresponding empty vector controls (HEK293T-ctrl and HEK293 SLC35A1 KO-ctrl) as previously described^10^. HEK293T-HLA-DR and -ctrl and HEK293 SLC35A1 KO-HLA-DR and -ctrl were selected with 0.5 μg/mL puromycin and 100 μg/mL hygromycin B. HLA-DR expression was confirmed by flow cytometry.

### Primary human nasal epithelial cultures

Primary human nasal epithelial cells from two different donors, NEpC_AB038 (male, 73 years old, Caucasian, non-smoker) and NEpC_AB063 (female, 41 years old, Caucasian, non-smoker) were purchased from Epithelix. Cells were grown in airway epithelium basal growth medium (Promocell, 212601) supplemented with an airway growth medium supplement pack (Promocell, 39160) and 10 µM Y-27632 (Tocris, 1251). For differentiation, transwell plates with 6.5 mm filter inserts (Corning, CLS3470) were coated with collagen: a 0.5 mg/ml collagen (Sigma-Aldrich, C7774) stock in 0.5 M acetic acid (Merck, 100063.1000) was diluted to 0.15 mg/ml in PBS before coating the filters. A total of 50,000 NEpCs were seeded onto the coated transwell filters in a 1:1 mixture of airway epithelium basal growth medium and DMEM, which was supplemented with an airway growth medium supplement pack (Gray’s medium), and grown until confluence was reached. For differentiation at air liquid interface (ALI), the medium was removed from the apical compartment, and Gray’s medium in the basal compartment was supplemented with 150 ng/mL retinoic acid (Sigma-Aldrich, R2625). Cells were cultured at ALI for a minimum of 28 days prior to use. The medium in the basal compartment was refreshed every 2-3 days. The integrity of the epithelia was monitored by determining the transepithelial electrical resistance (TEER) weekly using an ERS-2 meter (Millicell). To measure TEER in representative wells, Gray’s medium is added to the apical compartment for the duration of the measurements. TEER is normalized to the area of the transwell insert and given as area unit resistance (Ω*cm^2^). We consider cultures with a normalized TEER above 300 as intact^26^.

### Viruses

Strain H5N2 MD/11 (a kind gift of Dr. Andrew Bowman, Ohio State University) was grown in 10-day-old embryonated chicken eggs. Strain H11N6 A/Duck/England/1/1956 was grown in MDCK cells. Virus titers were determined by plaque assay on MDCK cells. Pseudotyped H5 TX/24 wt and E255W Renilla viruses with internal and NA segments from VN/04 (H5N1) was generated on MDCKII-H5-TX/24 (wt or mutas previously described^27,28^ and titered on MDCKII-H5 VN/04. All viruses were sequence-verified by Next Generation Sequencing^27^.

### Construction of expression plasmids

For VLP production, the HA and NA genes from the corresponding IAV strains were cloned into the expression vector pCAGGS using the restriction enzymes NotI and XhoI. The gene constructs JP/57 H2 and N2, NY/78 H2 and N2, PE/10 H18 and VN/04 H5 and N1 were previously described^10,14^. The genes TS/05 H5 and N3, ZA/06 H5, MD/11 H5, HN/11 H5, and HO/21 H5 and N3, H5 TX/24 were synthesized as cDNAs (ThermoFisher). The gene constructs for H5 HA from strains ID/05, HK/10, KH/23, ES/22, MA/22 and CL/23 were synthesized in the pUC57 vector (Genscript). The HA segment was amplified (Takarabio, 639298) with universal primers and then cloned into SapI (NEB, R0569S) digested pDZ vector backbone through In-Fusion cloning (Takarabio, 638948) (Fw: CCGAAGTTGGGGGGGAGCAAAAGCAGG; Rv: GGCCGCCGGGTTATTAGTAGAAACAAGG (Sigma-Aldrich). Accession numbers are given in Supplementary Table 1 and Table 2.

### Construction of H5 and N2 MD/11 virus rescue plasmids

For the H5 gene, the non-coding regions and SapI restriction sites were added to the cDNA using nested Q5-High-Fidelity PCR (New England Biolabs, E0555S). The N2 gene flanked with SapI restriction sites was synthesized by ThermoFisher. Both genes were cloned into rescue vector pPolI using FastDigest LguI (ThermoFisher, FD1934). Primers used for nested PCR are provided in Supplementary Table 3.

### Site-directed mutagenesis

The cDNAs from JP/57 H2, NY/78 H2, PE/10 H18 and VN/04 H5 were cloned into pUC plasmid using XhoI and NotI restriction sites. Mutations were introduced by site-directed mutagenesis using the GeneArt™ Site-Directed Mutagenesis System (Invitrogen, A13282) according to manufacturer’s instructions. Mutations on MD/11 H5 and TX/24 H5 were introduced with primers via targeted PCR amplification using Q5 High-Fidelity DNA Polymerase (New England Biolabs, M0491L). After mutagenesis, the inserts were cloned into the expression plasmid pCAGGS or the rescue vector pPolI using In-Fusion (Takara, 639650) assembly according to manufacturer’s instructions. Primers used for mutagenesis are listed in Supplementary Table 3.

### Virus rescue

The recombinant viruses (6+2) H5N2 MD/11 were generated with a reverse genetic system based on pPolI and pCAGGS plasmids. 500,000 HEK293T cells per well were seeded in a 6-well plates, pre-treated with poly-L-lysine, in DMEM supplemented with 10% FBS, 100 U/ml penicillin/streptomycin at 37 °C. After 24 h, the cells were co-transfected with twelve plasmids in (Gibco, 31985062) with FuGENE® HD Transfection Reagent (Promega, E5911). From the plasmids, eight of them correspond to pPolI plasmids encoding the vRNA segments PB1, PB2, PA, NP, M and NS from WSN/33, and the HA (wildtype or mutant) and NA from MD/11. The four remaining plasmids correspond to pCAGGS expression plasmids encoding the polymerase subunits PB1, PB2 and PA and NP. At 24 h post transfection, 400,000 MDCK cells were co-seeded with the transfected cells in OptiMEM with 1 µg/ml of TPCK trypsin (Sigma-Aldrich, T1426). At 48 h after co-seeding, the supernatant was collected, clarified by centrifugation at 3,000 rpm for 5 min and plaqued on MDCK. After 72 h, individual clonal populations were selected, grown in MDCK cells, and sequence verified by Next Generation Sequencing. Virus titers were determined by plaque assay on MDCK cells.

### Luciferase-encoding HIV-based VLP production and infection

For VLP production, 600,000 HEK293T cells per well were seeded in a 6-well plate pre-treated with poly-L-lysine in DMEM supplemented with 10% FBS and 100 U/ml penicillin/streptomycin. After 24 h, cells were co-transfected with 0,5 µg pCAGGS-HA, 0,5 µg of pCAGGS-NA and 2,8 µg of pNLLuc-AM^29^ diluted in OptiMEM with FuGENE® HD Transfection Reagent. After 8 h at 37 °C, the medium was exchanged to OptiMEM with 100 U/mL penicillin/streptomycin. At 72 h post-transfection, supernatant was collected and cleared from cell debris by centrifugation at 3,000 rpm for 5 min. For HA cleavage, VLPs were treated with 5 µg/ml TPCK-trypsin for 15 min at 37 °C. Subsequently, the reaction was inhibited using 10 µg/ml trypsin inhibitor from soybean (Sigma-Aldrich, T6522) for 20 min at 37 °C and aliquots were stored at −80 °C.

For VLP infection, 12,000 cells per well were seeded in triplicates in a 96-well plate in DMEM supplemented with 10% FBS and 100 U/ml penicillin/streptomycin. After 24 h, cells were infected for 90 min at 37 °C. After incubation, the inoculum was removed, cells were washed with PBS and incubated at 37 °C in DMEM supplemented with 20% FBS, 100 U/ml penicillin/streptomycin. At 72 h post-infection, luciferase signal was measured using the ONE-Glo Luciferase Assay System (Promega, E6120) on a PerkinElmer Envision plate reader. Data was collected using Envision Manager software and analyzed with GraphPad Prism.

### Luciferase-encoding rVSVΔG pseudotyped VLP production and infection

For VLP production, 600,000 HEK293T cells per well were seeded in a 6-well plate pre-treated with poly-L-lysine. After 24 h, the cells were co-transfected with 2 µg of pCAGGS-HA and NA plasmids diluted in OptiMEM with FuGENE® HD Transfection Reagent. After 24 h, the transfected cells were infected with rVSVΔG pseudotyped with G (MOI 4) for 90 min at 37 °C. After infection, the inoculum was removed, cells were washed with PBS, and kept in DMEM supplemented with 20% FBS, 100 U/ml penicillin/streptomycin and 1 µg/ml of anti-VSV G antibody (1:1,000; Kerafast, EB0010,). At 24 h post-infection, supernatant was collected and cleared from cell debris by centrifugation at 3,000 rpm for 5 min. For HA cleavage, VLPs were treated with 5 µg/ml TPCK-trypsin for 15 min at 37 °C. Subsequently, the reaction was inhibited with treatment using 10 µg/ml trypsin inhibitor from soybean for 20 min at 37 °C and aliquots were stored at −80 °C.

For VLP infection, 12,000 cells per well were seeded in triplicates in a 96-well plate in DMEM supplemented with 10% FBS and 100 U/ml penicillin/streptomycin. After 24 h, cells were infected for 90 min at 37 °C. After incubation, the inoculum was removed, cells were washed with PBS and incubated at 37 °C in DMEM supplemented with 20% FBS, 100 U/ml penicillin/streptomycin. At 7 h post-infection, luciferase signal was measured using the ONE-Glo Luciferase Assay System on a PerkinElmer Envision plate reader. Data was collected using Envision Manager software and analyzed with GraphPad Prism.

### Antibody-mediated blocking of HLA-DR-dependent entry

10,000 MDCKII-HLA-DR cells were seeded in triplicates in a 96-well plate the day before infection. After one wash with PBS, cells were pre-cooled on ice for 15 min and incubated without or with anti-His (30 µg/ml; Abcam, ab18184) or anti-MHC-II antibody (30 µg/ml; BD Biosciences, 361702) in OptiMEM for 60 min on ice. After incubation, the supernatant was removed and cells were infected with luciferase-encoding rVSVΔG VLPs in the presence of the antibodies for 120 min at 37 °C. After incubation, the inoculum was removed, cells were washed with PBS and incubated at 37 °C in DMEM supplemented with 10% FBS. At 7 h post-infection, luciferase signal was measured using the ONE-Glo Luciferase Assay System on a PerkinElmer Envision plate reader. Data was collected using Envision Manager software and analyzed with GraphPad Prism.

### H5 TX/24 Renilla virus infection

MDCKII-ctrl, HEK293 SLC35A1 KO-HLA-DR and -ctrl cells were infected with H5 TX/24 Renilla wt and E255W mutant viruses as previously described^27^. Briefly, 50,000 cells per well were seeded onto poly-L-lysine-coated 96-well plates. The following day, cells were infected at an MOI of 0.01 for 1 h at 37 °C. After removing the inoculum, cells were cultured in DMEM containing 0.1% FBS, 0.3% BSA, 20 nM HEPES, 100 U/ml penicillin-streptomycin, and 6 µM EnduRen (Promega, E6482) Renilla luciferase substrate. Luciferase activity was measured at the indicated times post infection using a luminometer, and relative light units (RLUs) were quantified over time.

### Western Blot

To assess the HA protein content in the VLP preparations and the transfected HEK293T cells, samples were lysed with 4x Laemmli Sample Buffer (Bio-rad, 1610747) and boiled for 5 min at 95 °C. Proteins were separated by electrophoresis using the Bolt 4-12 % Bis-Tris Plus Gel (Invitrogen, NW04120BOX) for 90 min at 120 V in Bolt MES SDS Running Buffer (Invitrogen, B0002). Proteins were transferred from the gel matrix to a nitrocellulose membrane (GE Healthcare, 10600001) for 1 h at 13 V in Bolt Transfer Buffer (Invitrogen, BT0006). For blocking, the membrane was incubated in powdered milk (Roth Carl, T145.3) diluted to 5% in PBS-Tween 0.05% for 1 h at room temperature (RT). For staining, the membrane was incubated overnight at 4 °C with primary antibodies rabbit α-H18 (1:5000; Sino Biological, 40324) and mouse α-VSV-M (1:5000; Kerafast, 23H12), and secondary antibodies IRDye® 800CW Goat anti-Rabbit (1:2500; Li-Cor, 926-32211) and IRDye® 680RD Goat anti-Mouse (1:2500; Li-Cor, 926-68070). The proteins were detected via fluorescence signal using a LI-COR Odyssey FC and Image Studio Lite software.

### Transfection of HEK293T cells with MHC-II constructs

For transfection, 25,000 HEK293T cells per well were seeded in triplicates in a 96-well pre-treated with poly-L-lysine. After 24 h, cells were transfected with a plasmid control or co-transfected with plasmids encoding for the alpha and the beta chain from *Aythya fuligula* (tufted duck) HLA class II histocompatibility antigen, DR (Af-DRA: XM_032205226.1, Af-DRB: XM_032205134.1), human HLA class II histocompatibility antigen, DP (HLA-DPA1: NM_001242524.1, HLA-DPB1: NM_002121.5), human HLA class II histocompatibility antigen, DQ (HLA-DQA1: NM_002122.3, HLA-DQB1: NM_002123.4), *Mus musculus* (mouse) HLA class II histocompatibility antigen (H2-EA: NM_010381, H2-EB: NM_010382.2), HLA class II histocompatibility antigen A (H2-AA: NM_010378.2, H2-AB1: NM_207105.3), *Zalophus californianus* (sea lion) HLA class II histocompatibility antigen, DR (Zc-DRA: XM_035728695.1, Zc-DRB: AY491464.1), *Sus scrofa* (pig) HLA class II histocompatibility antigen, DR (SLA-DRA: NM_001113706, SLA-DRB1: NM_001113695.1), *Pteropus alecto* (black flying fox) HLA class II histocompatibility antigen, DR (PA-DRA and PA-DRB^30^*), Cygnus atratus* (black swan) HLA class II histocompatibility antigen (CA-DRA: XM_035572397.1, CA-DRB: XM_035572399.1) and *Gallus gallus* (chicken) HLA class II histocompatibility antigen (B-LA: NM_001245061.1, BL-B: NM_001318995.2) using Lipofectamine2000 (ThermoFisher, 11668-019). At 24 h post transfection, cells were infected with VSV as described in section “luciferase-encoding rVSVΔG pseudotyped VLP production and infection”.

### Structural analyses and polar interaction visualization

For structural analyses we used the structures of the H2 proteins 2WRD, 2WRF, 2WRC, 2WR0 and 4W8N available from the Protein Database and a homology model of the H2 protein from NY/78 rendered by Swiss-Model software^31,32^. PyMOL.2 software was employed for visualization, superposition and prediction of polar contact interactions.

### GISAID database scanning and isolate analyses

H5 HA coding sequences were downloaded from GISAID EpiFlu™ Database, the global data science initiative^33^. HA sequences were screened for the MHC-II entry competence motif S114, K125a and E255 via a ScanProsite^29^ search using custom pattern definitions targeting the positions of interest. Classification of NA-segment, region, clade and host was extracted from GISAID’s metadata and manually curated using spreadsheet-analysis.

### Sequence alignment and phylogenetic trees

For the sequence alignment in Fig. 1c, HA sequences from isolates previously tested for HLA-DR^14^ entry were selected for alignment. Accession numbers are available in Supplementary Table 4. For the phylogenetic tree of the 55 candidate isolates in Supp. Fig. 2, the H5 amino acid sequences were downloaded from the GISAID database. In all cases, the multiple sequence alignment was performed using the MAFFT algorithm (FFT-NS-2), as implemented in MegAlign Pro version 17.4.2 (DNASTAR Inc.). For the phylogenetic tree, a maximum-likelihood tree was generated using RAxML via the same software package and visualized and annotated with iTOL^34^.

### Infection of engineered cell lines and detection via immunofluorescence

For virus infection, 12,000-15,000 cells were seeded in a 96-well plate format in DMEM supplemented with 10% FBS and 100 U/ml penicillin/streptomycin. After 24 h, cells were inoculated with the indicated viruses diluted in infection PBS (PBSi) (PBS supplemented with 0.3% BSA, 1 mM Ca^2+^/Mg^2+^, 100 U/ml penicillin/streptomycin) for 1 h at 37 °C. After incubation, the inoculum was removed, cells were washed with PBS and incubated at 37 °C in DMEM supplemented with 0.1% FBS, 0.3% BSA, 20 mM Hepes, 100 U/ml penicillin/streptomycin. At 7 h post infection, cells were washed twice with PBS and fixed with 3.7% formaldehyde (ThermoFisher, 28908) for 15 min at RT. For detection of infection via immunofluorescence, cells were blocked and permeabilized with confocal buffer consisting of PBS supplemented with 50 mM NH4Cl, 0.1% saponin and 2% BSA (IgG-free or Cohn-fraction, Roth, CP84.2) at 4 °C overnight. Next, cells were washed with PBS and stained with mouse monoclonal anti-NP primary antibody (1:5; ATCC, HB-65) diluted in confocal buffer for 1 h at RT. Cells were washed twice with PBS and stained with secondary antibody Alexa Fluor 488 donkey anti-mouse (1:1000; ThermoFisher, A21202) and 4′,6-diamidino-2-phenylindole (DAPI) (1:1000; Sigma-Aldrich, 10236276001) for 1 h at RT. After incubation cells were washed twice with PBS, and samples were visualized with the inverted contrasting microscope Leica DMIL. Images were acquired and analyzed with LAS X software version 3.7.6.25997.

### Infection of engineered cell lines and evaluation of viral replication kinetics

For virus infection, 12,000 Calu-3 HLA-DRA KO-HLA-DRA or -ctrl cells per well were seeded in duplicates in a 96-well plate in DMEM supplemented with 10% FBS and 100 U/ml penicillin/streptomycin. After 24 h, cells were inoculated with the indicated viruses diluted in PBSi for 1 h at 37 °C. After incubation, the inoculum was removed, cells were washed with PBS and incubated at 37 °C in DMEM supplemented with 0.1% FBS, 0.3% BSA, 20 mM Hepes, 100 U/ml penicillin/streptomycin and 1 µg/ml TPCK-trypsin. At indicated times post-infection, samples were collected, stored -80 °C and virus titers determined by plaque assay on MDCK cells.

### Immunofluorescent staining on primary human nasal and bronchial epithelial cells

The experiment was done in two independent nasal donors, NEpC_AB063 (63) and NEpC_AB038 (38) and two independent bronchial donors, BEpC_AB051 (51) and BEpC_AB079 (79). For HLA-DR staining and tight junction staining, the apical side was washed three times with PBS to remove mucus. The cells were fixed in 4% paraformaldehyde in PBS for 15 min and further blocked for unspecific staining for 30 min with blocking buffer (PBS supplemented with 3% BSA (Sigma-Aldrich, A7906)). Cells were first stained for surface HLA-DR, using an anti-HLA-DR antibody (1:500; BioLegend, 307602) for 1 h at RT. The antibody was then washed off three times with blocking buffer before permeabilizing the cells for 15 min with the permeabilization buffer (PBS supplemented with 50 mM ammonium chloride (Sigma-Aldrich, 254134), 0.1% saponin (Sigma-Aldrich, 47036), and 2% BSA (Sigma-Aldrich, A7906)). This allowed for staining for tight junctions using anti-ZO-1 antibody (1:50; ThermoFisher, 61-7300) in permeabilization buffer. Primary antibodies were washed away three times with permeabilization buffer. Cells were finally stained with secondary antibodies for 1 h at RT: anti-mouse-IgG-AF488 (1:1,000; ThermoFisher, A-11029) and anti-rabbit-IgG-AF546 (1:1,000, ThermoFisher, A-10040), and nuclei were stained with DAPI. For co-staining of HLA-DR with ciliated and secretory markers, the apical side was washed three times with PBS to remove mucus. For ciliated cell staining, the cells were stained (apical side) using the SiR-tubulin kit (Spirochrome CY-SC002) for 1 h at 37 °C. The SiR-tubulin and verapamil reagents were diluted 1:1,000 in Gray’s medium, as previously described^15^. Cells were washed once with PBS before proceeding. The cells were fixed in 4% paraformaldehyde in PBS for 15 min and further blocked for unspecific staining for 30 min with blocking buffer. For staining of HLA-DR and ZO-1 in a sample, cells were first stained for surface HLA-DR, using an anti-HLA-DR antibody (1:500; BioLegend, 307602) for 1 h at RT. The antibody was then washed off three times with blocking buffer before permeabilizing the cells for 15 min with the permeabilization buffer. This allowed for staining for tight junctions using anti-ZO-1 antibody (1:50; ThermoFisher, 61-7300) in permeabilization buffer. For staining of goblet cells and tight junctions in a sample, blocking was done with the permeabilization buffer before cells were incubated with an anti-MUC5AC antibody (1:200; Abcam, ab3649) and an anti-ZO-1 antibody (1:50; Thermo Fisher Scientific, 61-7300) for 1 h at RT. Primary antibodies were washed away three times with permeabilization buffer. Cells were finally stained with secondary antibodies for 1 h at RT: anti-mouse-IgG-AF488 (1:1,000; ThermoFisher, A-11029) and anti-rabbit-IgG-AF546 (1:1,000; ThermoFisher, A-10040), and nuclei were stained with DAPI. For selected samples, cells were then stained for HLA-DR using the Alexa Fluor® 647 anti-human HLA-DR antibody (BioLegend, 307622). The membranes were cut out of the inserts and mounted onto a microscope slide by using ProLong™ Gold Antifade Mountant (Thermo Fisher Scientific, P36930). Cells were imaged using a DMi8 microscope (Leica, Germany) (63x and 100x objectives). The images were processed using the THUNDER Large Volume Computational Clearing algorithm (Leica). Maximum projection images of z-stacks were generated using LAS X (Leica).

### Determining early infection levels in primary human nasal epithelial cells

The experiment was done in two independent nasal donors, NEpC_AB063 (63) and NEpC_AB038 (38). The cellular apical side was washed three times with PBS to remove mucus. Cells were inoculated with the WT, the mutant (600,000 PFU used per insert), or mock infected. The virus was added on the apical side in PBS supplemented with 0.3% BSA, 1 mM Ca^2+/^Mg^2+^ and 100 U/ml penicillin-streptomycin and incubated at 37 °C. At 1 h post-infection, the inoculum was removed and the apical side of the cells was washed with PBS. At 8 h post-infection, the cells were trypsinized by adding trypsin-EDTA. The trypsinized cells were resuspended in warm DMEM/F12 (ThermoFisher, A4192001) supplemented with 5% FBS . The resuspended cells were washed once with PBS (2,000 rpm for 5 min at 4 °C), before being stained using the LIVE/DEAD Fixable Near-IR Dead Cell Stain (1:1,000; ThermoFisher, L10119,) for 30 min at 4 °C. The live/dead cell marker was washed away once in PBS. The cells were fixed in 4% paraformaldehyde in PBS and blocked for 15 min in blocking buffer (5% normal goat serum (Gibco, 16210064) in PBS). Cells were then stained for surface HLA-DR using anti-HLA-DR-BV421 (1:50; BioLegend, 307635) for 1 h at RT in blocking buffer. The unbound antibodies were washed away twice with blocking buffer. The cells were permeabilized using permeabilization buffer for 5 min at RT. The viral nucleoprotein (NP) was stained using NP-AF488 (Genetex, GTX14213, ThermoFisher, A88062) overnight at 4 °C in FACS buffer. The unbound antibodies were washed away twice with FACS buffer. A minimum of 20,000 events were acquired with the BD FACSymphony™ A1 Cell Analyzer (BD Biosciences), the data was collected with BD FACSDiva and analysed with FlowJo™ v.10 software (BD Life Sciences).

### Infection of primary nasal human epithelial cells and evaluation of viral replication kinetics

For infection with recombinant viruses (6+2) H5N2 MD/11, primary nasal cultures were washed with PBS three times and infected with 12500 PFU of virus diluted in PBSi for 1 h at 37 °C. After incubation, the inoculum was removed, and cells were washed once with PBS. At indicated times post infection, 60 µL of PBS were added to the cells for 5 min at 37 °C and then collected and stored at -80 °C. Virus titers were determined by plaque assay on MDCK cells. For infection with H5 TX/24 Renilla, primary nasal and bronchial cultures were washed with PBS three times and infected with 400,000 PFU of virus diluted in PBSi for 1 h at 37 °C). After incubation, the inoculum was removed, cells were washed once with PBS and incubated at 37 °C for 1 h. Next, the cells were trypsinized by adding trypsin/EDTA. The trypsinized cells were resuspended in warm TNS (0.05% trypsin inhibitor, 0.1% BSA, PromoCell, C-41120). The resuspended cells were centrifuged at 2,000 rpm for 5 min at 4 °C, and resuspended in Gray’s medium containing 6 µM EnduRen Renilla luciferase substrate. Luciferase activity was measured at the indicated times post infection using a luminometer, and relative light units (RLUs) were quantified over time.

### Competition experiments on engineered cell lines

To perform the competition assays, a mixture of 31% wildtype and 69% mutant of recombinant (6+2) H5N2 MD/11 viruses was generated in PBSi. For infections, 400 000 cells per well were seeded in 12-well plates using DMEM supplemented with 10% FBS and 100 U/ml penicillin/streptomycin. After 24 h, cells were inoculated with the virus mixture at MOI 0.01 for 1 h at 37 °C. The inoculum was then removed, cells were washed with PBS and cultured at 37 °C in DMEM supplemented with 0.1% FBS, 0.3% BSA, 20 mM Hepes, 100 U/ml penicillin/streptomycin and 1 µg/ml TPCK-trypsin. At 72 h post-infection, the supernatants were collected for viral RNA extraction using the QIAamp® Viral RNA Extraction Kit (Qiagen, 52904). To assess variant frequency for inoculum and infected samples, a 531 bp fragment from the H5 gene was amplified using the qScript XLT 1-Step RT-PCR (Quantibio, 95143-020) kit and sequenced using Illumina next-generation sequencing. Reads were aligned to the H5 reference sequence using SMALT v0.7.6^35^ and the frequency of codons GAA (glutamic acid, E255, wildtype) and TGG (tryptophan, W255, mutant) was calculated with lofreq v2.1.5^36^, by means of the end-to-end tool SmaltAlign (https://github.com/medvir/SmaltAlign). The resulting frequency of codons was then used to quantify each viral variant.

### Competition experiments on primary nasal human epithelial cells

To perform the competition assays two mixtures of recombinant (6+2) H5N2 MD/wt and mutant viruses (wildtype 31%/mutant 69% and wildtype 4%/mutant 96%) were generated in PBSi. Differentiated primary nasal and bronchial human epithelial cells were infected with the mixture at a MOI 0.1 for 1 h at 37 °C. The inoculum was then removed, cells were washed with PBS and cultured at 37 °C. At 72 h post-infection, the supernatants from passage one were collected in PBS for viral RNA extraction using the QIAamp® Viral RNA Extraction Kit. To perform a second passage, the supernatant from passage one was titrated and used to inoculate human primary cultures from the same donor with MOI 0.1. At 72 h post-infection, the supernatants from passage two were collected in PBS for viral RNA extraction using the QIAamp® Viral RNA Extraction Kit. To assess variant frequency for inoculum and infected samples a 531 bp fragment from the H5 gene was amplified using the qScript XLT 1-Step RT-PCR kit and sequenced using Illumina next-generation sequencing. Reads were aligned to the H5 reference sequence using SMALT v0.7.6^35^ and the frequency of codons GAA (glutamic acid, E255, wildtype) and TGG (tryptophan, W255, mutant) was calculated with lofreq v2.1.5^36^, by means of the end-to-end tool SmaltAlign (https://github.com/medvir/SmaltAlign/releases). The resulting frequency of codons was then used to quantify each viral variant.

### *In vivo* competition assays in ferrets

For *in vivo* competition assays, a mixture comprising 31% wildtype and 69% mutant of recombinant viruses (6+2) H5N2 MD/11 was prepared in PBSi. Four-month-old male ferrets (*Mustela putorius furo*; Triple F Farms, USA) were used in this study. Prior to infection, the animals were transferred to the BSL-3 enhanced laboratory under appropriate biosafety containment conditions and allowed to acclimate before the experimental procedures. Ferrets were anesthetized via intramuscular injection of ketamine and xylazine (25 and 2 mg/kg, respectively) and inoculated intranasally with 1 mL of viral inoculum (a total of 150,000 PFU; 500 µL per nostril). Following inoculation, the ferrets were individually housed and monitored daily. Throat swab specimens were collected using sterile swabs, immediately placed in AVL buffer (Qiagen), and stored at −80 °C until further processing. At 3 days post infection, the animals were deeply anesthetized with ketamine and xylazine and subsequently euthanized by intracardiac administration of sodium pentobarbitone (140 mg/kg). Nasal turbinates, olfactory bulbs, lung tissues, and bronchoalveolar lavage fluid (BALF) were collected at necropsy. BALF was obtained from the right cranial and left caudal lung lobes, while the remaining lobes were isolated by clamping. Additionally, the left cranial, right middle, and right caudal lung lobes were collected. All collected specimens were immediately placed in AVL buffer (Qiagen) and stored at −80 °C until processing. Finally, RNA was extracted from all collected samples using QIAamp® Viral RNA Extraction Kit for subsequent downstream analyses. All animal procedures were approved by the Institutional Animal Care and Use Committee (IACUC) of the Icahn School of Medicine at Mount Sinai (protocol no. IPROTO202300000121).

To assess variant frequency of infected samples a 531 bp fragment from the H5 gene was amplified using the qScript XLT 1-Step RT-PCR kit and sequenced using Illumina next-generation sequencing. Reads were aligned to the H5 reference sequence using SMALT v0.7.6^31^ and the frequency of codons GAA (glutamic acid, E255, wildtype) and TGG (tryptophan, W255, mutant) was calculated with lofreq v2.1.5^32^, by means of the end-to-end tool SmaltAlign^33^ . The resulting frequency of codons was then used to quantify each viral variant.

### Quantification of IAV genome copies and MPF-DRA abundance in ferret tissues by dPCR

RNA was extracted by QIAamp Viral RNA Mini extraction kit (Qiagen, 52906) and eluted with elution buffer following manufacturer’s instructions. IAV genome copies were quantified by dPCR using the QIAcuity Digital PCR System and QIAcuity OneStep Advanced Probe Kit (Qiagen, 250132,), as previously described^37^. MPF-DRA transcripts and ATF4 as house-keeping gene^38,39^ in ferret samples were also measure by dPCR using the QIAcuity Digital PCR System. The primer sequences for each target are listed in Supplementary Table 3. A 12 µL single reaction mixture was prepared with 3 µL 4× OneStep Advanced Probe Mastermix, 0.12 µL 100× OneStep Advanced reverse transcriptase (RT) Mix, 1.2 µL HLA-DR Primer-Probe working solution (0.8 µM final concentration of each primer and 0.4 µM final concentration for probe), 1.2 µL reference gene (ATF4) Primer-Probe working solution (0.8 µM final concentration of each primer and 0.4 µM final concentration for probe), 1.5 µL Enhancer GC, 1.98 µL RNase-free water, and 3 µL of RNA sample diluted within dPCR detection range (<10^4^ copies/µL) or non-template control. The reactions were transferred into QIAcuity Nanoplate 8.5k 24-well or 96-well (Qiagen, 250011 or 250021) and dPCR was conducted by QIAcuity One Digital PCR System (QIAcuity one, 5-plex, Qiagen, 911020). The following conditions were used for the one-step cycling dPCR program: 40 min at 50 °C for reverse transcription, 2 min at 95 °C for enzyme denaturation, followed by 40 cycles of 95 °C for 5 s, then 60 °C for 30 s for annealing and extension. The absolute transcript level (copies/µL) was calculated using integrated QIAcuity Software Suite. Each sample was processed as a duplicate reaction; MPF-DRA transcript level was normalized to the ATF4 reference in different ferret tissues.

### Biosafety

The entry assays were performed with replication-incompetent virus like particles pseudotyped with HA/NA from indicated strains at biosafety level 2. The authentic virus H5N2 virus MD/11 and the recombinant virus carrying the internal genes from WSN (H1N1) and pseudotyped with the surface proteins HA (wt and mut) and NA from MD/11 (H5N2) were handled at biosafety level 2 and work with these viruses was approved by the Swiss Federal Office of Public Health under approval numbers A240174-00 and A202813-00. All *in vivo* ferret experiments were conducted in an enhanced biosafety level 3 (BSL-3+) facility at the Icahn School of Medicine at Mount Sinai.

## Data availability

All data supporting the findings of this study are available within the paper and its supplementary information files. The following databases were used: Influenza Research Database (fludb.org), GISAID (gisaid.org), NCBI (ncbi.nlm.nih.gov) and PDB (rcsb.org).

## Code availability

The code for variant calling in the competition experiments has been deposited on GitHub: https://github.com/medvir/SmaltAlign

## ACKNOWLEDGEMENTS

This work was supported by grants from the Swiss National Science Foundation to SSt (310030_204166; 3200-0-242972). This work was also partly supported by CRIPT (Center for Research on Influenza Pathogenesis and Transmission), a NIAID funded Center of Excellence for Influenza Research and Response (CEIRR, contract #75N93021C00014) to AG-S. KJ is supported by an NIAID predoctoral fellowship (F31AI194793) and AGW by the Wellcome Trust award 303026/Z/23/Z. The funders had no role in study design, data collection and analysis, decision to publish or preparation of the manuscript.

## AUTHOR CONTRIBUTIONS

PMB, SCP, LL, JvK, UK, ML, GL, VY, MSB performed experiments; PMB, JvK, UK, AGW, AGS, MS and SSt designed experiments; LMAF, KJ, LL generated reagents for the study, JBP performed bioinformatic analyses for the study; AGS, MS, and SSt supervised work and acquired funding; PMB, SCP, JvK and SSt wrote the manuscript.

