## Supplementary material for "Dual receptor specificity for sialic acid and human MHC-II in H5Nx influenza A viruses confers a fitness advantage in airway cultures and ferrets": Suppl._Figures_1-4

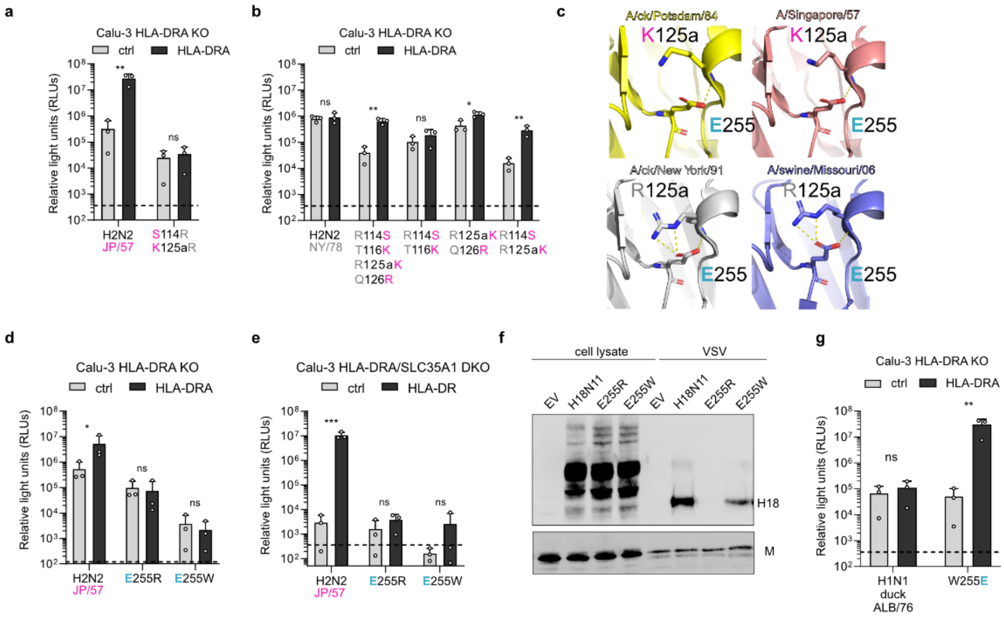


**Supplementary figure 1. Validation of mutations affecting HLA-DR-mediated entry**

(a) Calu-3 HLA-DRA KO-HLA-DRA or -ctrl cells were infected with luciferase-encoding, rVSV∆G-based VLPs pseudotyped with H2N2 (JP/57) carrying wild type H2 or the indicated mutant. Luciferase activity was measured at 7 h post-infection (hpi). (b) Calu-3 HLA-DRA KO-HLA-DRA or -ctrl cells were infected with luciferase-encoding, HIV-based VLPs pseudotyped with H2N2 (mallard/NY/78) carrying wild type H2 or the indicated mutants. Luciferase activity was measured at 72 hpi. (c) Structure-based analysis of polar contacts between residues R/K125a and E255 based on available H2 crystal structures (PDB: 2WRF[31] (A/Chicken/Potsdam/1984), 2WRC[31] (A/Singapore/1957), 2WR0[31] (A/Chicken/New York/1991) and 4W8N[32] (A/Swine/Missouri/2006)). Amino acids of interest are shown as sticks and the predicted electrostatic interactions as yellow dashed lines. (d) Calu-3 HLA-DRA KO-HLA-DRA or -ctrl cells were infected with luciferase-encoding, HIV-based VLPs pseudotyped with H2N2 (JP/57) carrying wild type H2 or the indicated mutants. Luciferase activity was measured at 72 hpi. (e) Calu-3 HLA-DRA/SLC35A1 DKO-HLA-DR or -ctrl cells were infected with luciferase-encoding rVSV∆G pseudotyped with H2N2 (JP/57) carrying wild type H2 or the indicated mutants. Luciferase activity was measured at 7 hpi. (f) Western blot analysis detecting H18 and VSV-M protein expression of HEK293T cells transfected with wild type or mutant H18 plasmids and luciferase-encoding rVSV∆G-based VLP preparations. (g) Calu-3 HLA-DRA KO-HLA-DRA or -ctrl cells were infected with luciferase encoding rVSV∆G pseudotyped with H1 and N1 from duck/ALB/76. Luciferase activity was measured at 7 hpi. VLP data are presented as means ± s.d. from $n = 3$ independent experiments. Dashed lines indicate the limit of detection. Statistical significance was determined using an unpaired two-tailed t-test on log-transformed RLUs. *$p \leq 0.05$, **$p \leq 0.01$, ***$p \leq 0.001$.

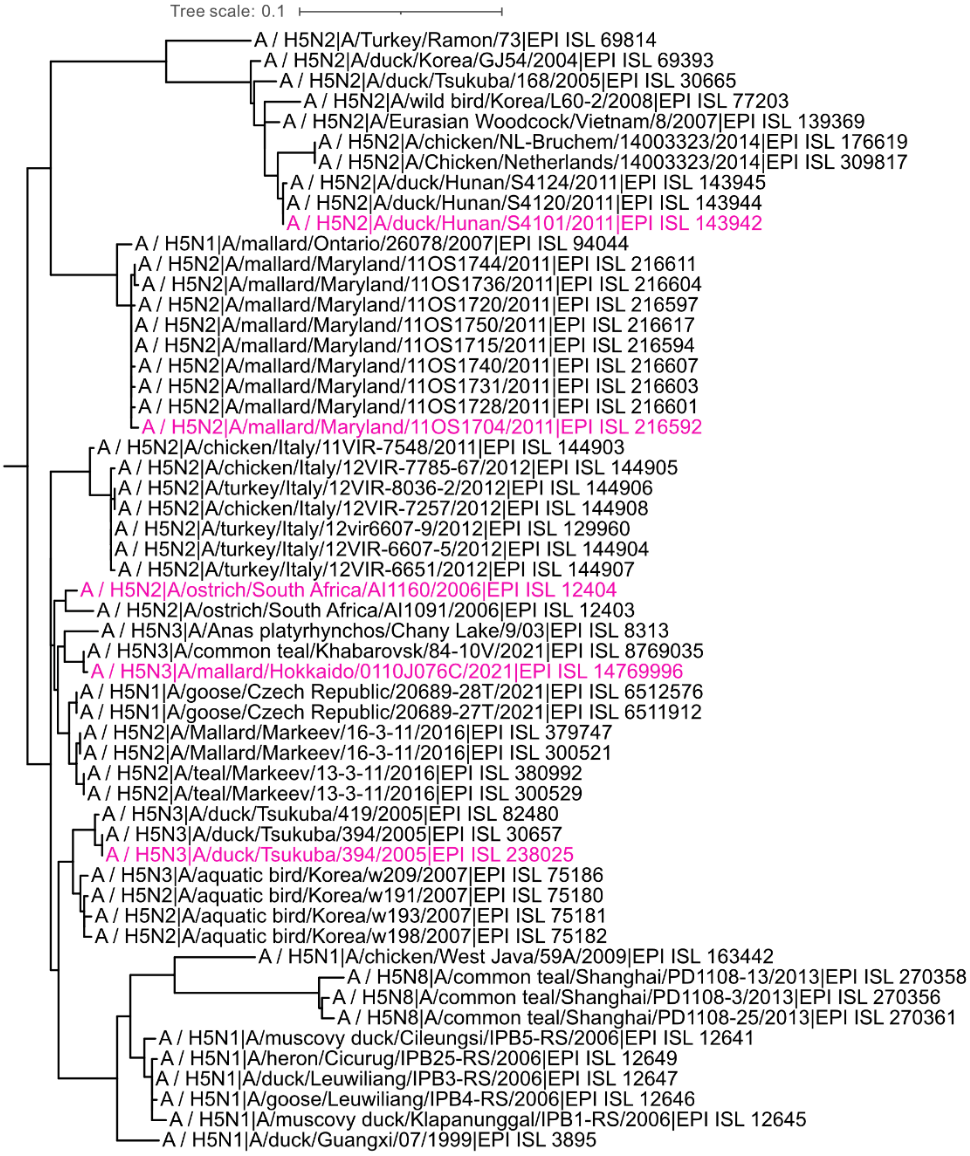


**Supplementary figure 2. Validation of MHC-II entry competence in H5 isolates.**

Phylogenetic tree of H5 amino acid sequences identified by filtering GISAID database for residues S114, K125a and E255. The isolates highlighted in pink were selected for HLA-DR entry competence testing.

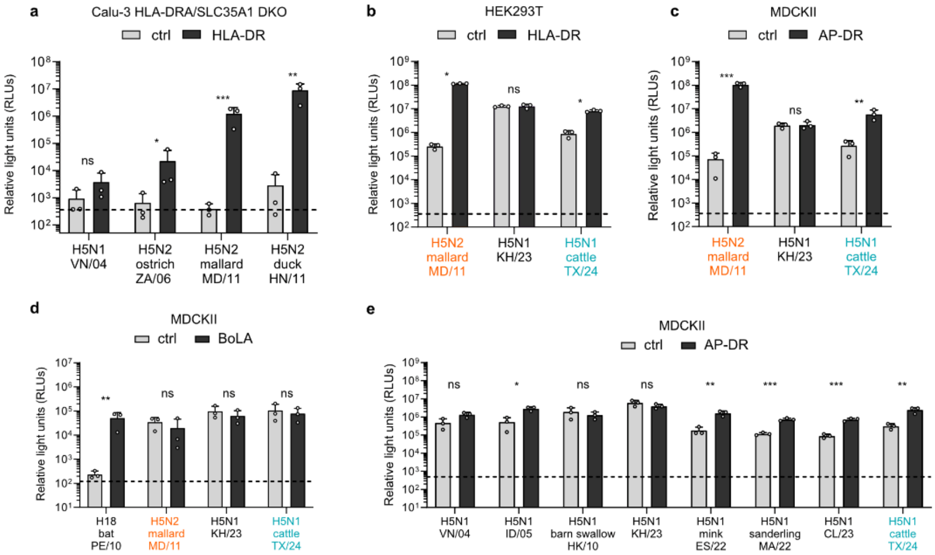


**Supplementary figure 3. Validation of MHC-II entry competence in H5 isolates.**

(a) Calu-3 HLA-DRA/SLC35A1 DKO-HLA-DR or -ctrl cells were infected with rVSV∆G pseudotyped with indicated H5 and N1 VN/04 or N2 mallard/NY/78. Luciferase activity was measured at 7 hours post-infection (hpi). (b) HEK293T-HLA-DR or -ctrl cells were infected with rVSV∆G pseudotyped with indicated H5 and N2 mallard/NY/78 or N1 VN/04. Luciferase activity was measured at 7 hpi. (c, d) MDCKII-ctrl, -AP-DR (HLA-DR orthologue from duck, *Anas platyrhynchos*) (c) or -BoLA (HLA-DR orthologue from cattle, *Bos taurus*) (d) cells were infected with rVSV∆G pseudotyped with indicated HAs and N2 mallard NY/78 or N1 VN/04. Luciferase activity was measured at 7 hpi. (e) MDCKII-AP-DR or -ctrl cells were infected with rVSV∆G pseudotyped with indicated HAs and N1 VN/04. Luciferase activity was measured at 7 hpi. Data are presented as means ± s.d. from $n = 3$ independent experiments. Dashed lines indicate the limit of detection. Statistical significance was determined using an unpaired two-tailed t-test on log-transformed RLUs. *$p \leq 0.05$, **$p \leq 0.01$, ***$p \leq 0.001$.

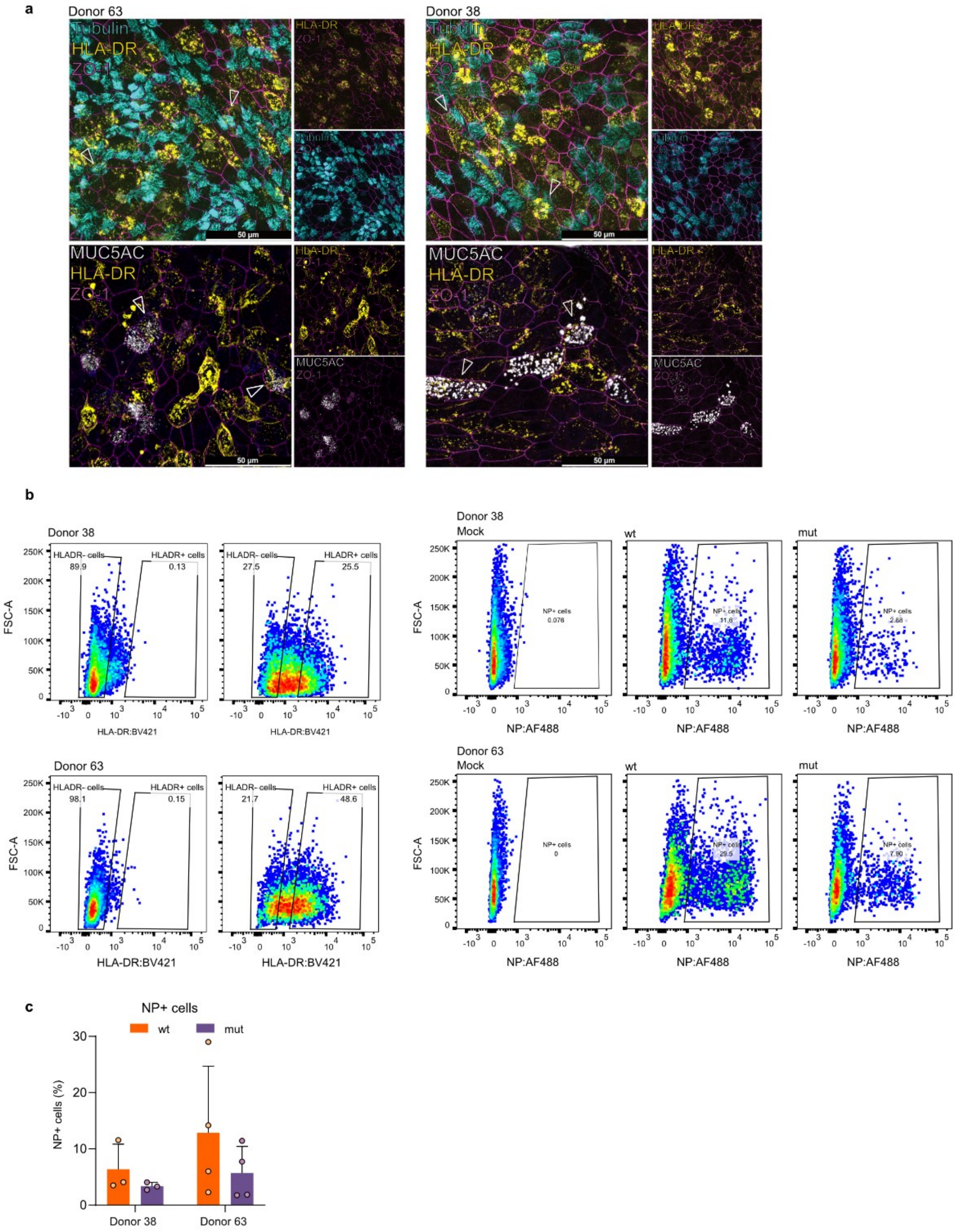


**Supplementary Figure 4. HLA-DR mediated entry competence confers an advantage for infection of primary human nasal cultures.**

(a) Differentiated primary human nasal epithelial cultures from 2 different donors (donors 38 and 63) were stained for either cilia (anti-tubulin; cyan), tight junctions (anti-ZO1; magenta), and surface HLA-DR (yellow) or a secretory cell marker (anti-MUC5AC; white), tight junctions (anti-ZO1; magenta) and intracellular HLA-DR (yellow). Z-stacks were transformed into maximum projection images. Representative images from donor 63 (left panels) and donor 38 (right panels) are shown. (b) Representative plots of the gating strategy to determine HLA-DR and NP positive and negative cells for Fig. 3f. (c) Primary nasal epithelial cells (donors 38 and 63) were infected with wild type (wt) and mutant (mut, E225W-I377T) viruses, and 8 hpi, the percentage of NP-positive cells was quantified via flow cytometry. Data are means $\pm$ s.d. from $n = 3$ (donor 38) and $n = 4$ (donor 63) independent experiments.
